# Plant Strand-seq resolves fine-scale genome structure and reveals genome-wide patterns of sister chromatid exchanges

**DOI:** 10.64898/2026.12.15.774440

**Authors:** Dylan R. Moxley, Vincent C.T. Hanlon, Cassandra Elphinstone, Eric Gerardo González Segovia, Aline Castellar Duarte, Yanni Wang, Daniel D. Chan, Loren H. Rieseberg, Peter M. Lansdorp, Marco Todesco

## Abstract

Strand-seq is a single-cell DNA sequencing approach that generates accurate representations of the genome structure. It has been used to support the construction of several high-quality genome assemblies, including the first human T2T assembly, and provides a genome-wide picture of polymorphic inversions and sister chromatid exchanges (SCEs)—markers of DNA damage that are invisible to most sequencing techniques. Strand-seq information would be particularly useful for plant genomes, which are often large, very repetitive, and prone to widespread inter-specific structural rearrangements. However, Strand-seq has so far largely been limited to animal cell cultures and has not yet been applied to plant species. Here, we adapt Strand-seq for plant species by developing a straightforward *in planta* approach, resulting in the generation of hundreds of nanolitre-volume libraries prepared from single nuclei. To demonstrate the utility of plant Strand-seq, we use this data to identify polymorphic inversions, detect previously unidentified misassemblies in a reference genome assembly, and scaffold a fragmented genome assembly. Strand-seq data also allowed us to map more than 1000 SCEs across the genome of sunflower, generating the most comprehensive map of SCE events in a plant species and revealing an enrichment of SCEs in gene-poor, transposon-rich B compartments of the genome.

## Introduction

Comprehensive knowledge of genome structure (the linear arrangement of DNA sequences on chromosomes) has become a fundamental component of studies across diverse branches of biology, including genetics, evolution, and conservation. Genome structure affects how sequences interact with each other and how they are inherited, with fundamental implications for the evolution of traits and species, as well as plant and animal breeding. The importance of understanding the structure of genomes, and how it varies within and between species, has been further highlighted by multiple studies linking chromosomal structural variation to a variety of processes, from local adaptation and patterns of gene flow, to human diseases and domestication traits^1–3^.

Technical advances in long-read sequencing technologies, combined with their increased affordability, have greatly simplified the process of producing high-quality genome assemblies and exploring chromosomal structural variation even for non-model species. Long sequencing reads can span moderately repetitive sequences and can be sufficient to obtain complete or nearly-complete assemblies for organisms with smaller genomes, or to resolve the gene space and short-range structure of larger genomes. However, more complex genomes can still present a challenge. In particular, plant genomes, including those of major crops like maize, sunflower, wheat, and sugarcane, are often large and highly repetitive^4–7^, hindering the resolution of chromosome structure and the generation of truly complete genome assemblies. Even the integration of long-range information on chromosome structure provided by Hi-C or optical maps^8,9^ can be insufficient to unequivocally reconstruct complex genomes. This can result in uncertainties or misassemblies that can hinder further research, such as association mapping and genetic mapping studies, and be misconstrued as chromosomal structural variants in comparative genomics studies.

Information that helps overcome these obstacles can be provided by Strand-seq, a single-cell sequencing technique that investigates the structure of genomes by sequencing only the DNA template strand used during replication^10–13^. By generating stranded sequence data across individual chromosome homologs, Strand-seq provides information on the structure of chromosomes. Within a single-cell Strand-seq library, all sequencing reads coming from an individual chromosome will have the same orientation (unless sister chromatid exchanges, SCEs, take place; see below). When compiled across multiple single-cell libraries, Strand-seq data can be used to attribute sequences to individual chromosomes, determine the orientation and order of contigs, phase homologous chromosomes, and map chromosomal rearrangements^11,13^. In contrast to Hi-C, Strand-seq provides information across the whole chromosome regardless of physical distance^12^. Importantly, this data is orthogonal and complementary to information provided by other sequencing and scaffolding techniques, and has been used, for example, to generate the first complete human genome sequence^14^. Strand-seq data can be directly integrated into genome assembly pipelines or used to correct/polish reference genomes after assembly^11,15^. When aligned against an existing genome assembly, Strand-seq data can also be used to detect errors in contig-level order/orientation, copy-neutral genomic rearrangements (inversions or translocations), or complex structural variants^11–13,16,17^.

In addition, Strand-seq provides information about the genome-wide location of SCE events, symmetrical DNA exchanges between sister chromatids that play an important role in homologous recombination-dependent repair of DNA breaks during or after DNA replication^18^. SCEs can provide important information about patterns of DNA damage across the genome. Their frequency has long been used to determine the effects on chromosome stability of chemicals or genetic mutations^19^, and is increased in genetic disorders such as Bloom syndrome^20^. However, since SCEs are conservative and do not result in alterations of the DNA sequence of the chromatids, they cannot usually be detected genetically, and are instead generally identified through cytological observations of labelled chromosomes. The earliest method to detect SCEs was developed in plants, using radio-labelled thymidine^21^; most modern techniques rely on visual inspection of Hoechst-stained chromosomes after two rounds of BrdU incorporation^22^. Despite methodological advances^23^, this is still a laborious and time-consuming process. In contrast, Strand-seq produces accurate measurements of SCEs in hundreds of cells after one round of BrdU incorporation, allowing for a more accurate determination of their frequency and distribution across chromosomes^24^.

Despite its usefulness, Strand-seq has rarely been used outside human genomics^11,25^ because of technical limitations: the original Strand-seq protocol required suspension cell cultures of dividing cells as input, which are not readily available for many species or genotypes. Here, we developed a straightforward approach to implement Strand-seq in plant species, bypassing the need for suspension cell cultures. To our knowledge, this is the first time Strand-seq has been successfully applied in plants. Plant Strand-seq data produced detailed information on the structure of the genome of sunflower, a major global oil crop with a large (∼3 Gbp), repetitive genome, and could detect structural variants, as well as misassemblies in a genome assembly. It also produced the most detailed genome-wide map of SCEs in a plant genome to date, revealing an association between the distributions of SCEs and transposon-rich heterochromatic regions of the genome. These analyses show that plant Strand-seq is a powerful approach to study genome structure and chromosomal instability in plants, and can be used to support the generation of highly complete and accurate assemblies for large, complex genomes.

## Results and discussion

The main technical barrier to the application of Strand-seq to plant systems is the need to obtain nuclei from cells that have incorporated the thymidine analogue 5-Bromo-2’-deoxyuridine (BrdU) in only one of the DNA strands of each chromosome (hemi-substituted BrdU+ nuclei). BrdU incorporation is key to obtain directional sequence information for individual chromosomes with Strand-seq. Exposure to ultraviolet light of single-nuclei sequencing libraries produced from BrdU-labelled nuclei causes nicks in the nascent DNA strands containing BrdU. The remaining unsubstituted DNA template strands (BrdU-) are processed to produce directional single-nuclei libraries, representing either the Crick (C; forward, or plus, strand of the reference assembly) or Watson (W; reverse, or minus) strand, based on the aligned 5′–3′ orientation of sequence reads.

Generation of these BrdU hemi-substituted cells is normally achieved by allowing cell lines to divide once in medium containing BrdU, which is incorporated in the nascent DNA strand that is generated before mitotic division. This generally requires the use of suspension cell cultures in logarithmic growth phase, which ensures that fluorescence-activated cell sorting (FACS) can be used to isolate a substantial population of cells or extracted nuclei that have undergone exactly one cell cycle in the presence of BrdU. Allowing multiple cell cycles in the presence of BrdU would result in cells for which some of the chromosomes would have BrdU incorporation in both strands – meaning that some chromosomes would be completely degraded by the UV treatment, and would not be sequenced at all. So far, this has limited Strand-seq applications to species for which such suspension cell cultures are already available or can be easily generated. Once BrdU+ nuclei are isolated, the Strand-seq procedure is largely agnostic to the species of origin, and can be performed without major modifications on both animals and plants.

To overcome this limitation, we pursued three possible strategies for incorporating BrdU in dividing plant cells: callus-derived suspension cell cultures, excised root apices, and cut stems. For all these experiments, we focused on cultivated sunflower, a major oil crop with a large, repetitive genome that is similar in size to the human genome, for which Strand-seq was initially optimized. In particular, we used the HA412HO inbred sunflower cultivar, one of the two main reference lines for sunflower genomics studies; a chromosome-level assembly (HA412HOv2) is already available for this cultivar^26^, allowing us to validate our Strand-seq results. First, we generated suspension cell cultures from different sunflower tissues. Because cells typically divide asynchronously in culture, we expected that only a minority of cells would be BrdU+ in a successful experiment. Since BrdU incorporation in DNA quenches the fluorescence of Hoechst dye, nuclei from cells that underwent more than one cell division in the presence of BrdU would have lower Hoechst signal than cells that underwent only one or no cell divisions, and would, therefore, appear as separate populations in flow cytometry analyses^27^. While we could produce suitable cell suspensions from calli obtained from sunflower leaf tissue (see Supplementary Methods), Hoechst fluorescence remained bright even after 72 hours of BrdU treatment (Fig. S1), suggesting low levels of BrdU incorporation. BrdU’s cytotoxicity^28–30^, which could contribute to low cell division rates in these cell suspensions, prevented us from further extending these treatments.

Next, we attempted to incorporate BrdU directly in growing plant meristematic tissues in roots or shoots, which continuously undergo cell division throughout most of the life of the plant. To do this, we fed a BrdU solution to root explants or cut sunflower stems, from which we harvested root tips and shoot apices, respectively. Nuclei obtained from root tissue showed only low levels of BrdU incorporation (Fig. S2); however, we could identify a distinct BrdU+ population in flow cytometry analyses for nuclei obtained from shoot apices (Fig 1a, Fig. S3). Cell division rates in plant cells are highly variable and can be influenced by internal and external factors^31,32^. To identify the optimal duration of the BrdU feeding treatment, we isolated nuclei from shoot apices that had been treated for 24, 48, and 72 hours. The size of the BrdU+ nuclei population increased with the length of the BrdU treatment. Plants started to show signs of stress (small chlorotic regions in leaves) after 48 hours of BrdU treatment, and visible leaf necrosis appeared at 72 hours.

**Fig. 1:**
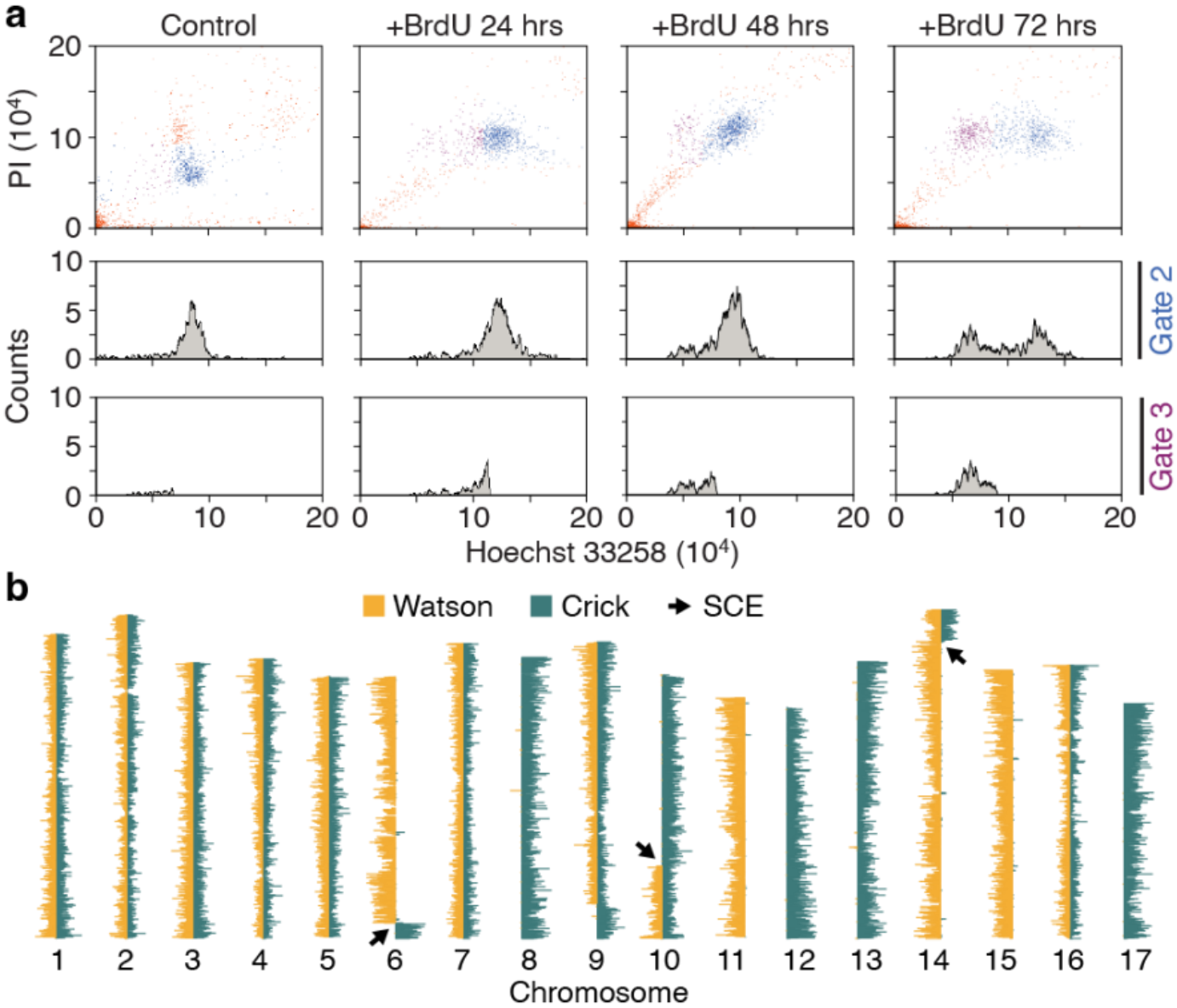
Plant Strand-seq. **a**, Flow cytometry plots of nuclei isolated from shoot apices of sunflower stems fed with a solution containing 1 mM BrdU and 5 µM 5-FdU. Gate 2 (blue) isolated putative intact nuclei from background signal; gate 3 (purple) isolated putative BrdU+ nuclei. **b,** Example Strand-seq data for a sunflower nucleus. Reads derived from Watson and Crick strands were mapped to the sunflower HA412HOv2 reference genome assembly. Bar heights are proportional to the number of Strand-seq reads mapped per bin. Arrows indicate sister chromatid exchanges.

Accordingly, we observed a decrease in the quality of flow cytometry signal from treated vs. untreated tissues. As for cell suspensions, this is likely due to cytotoxic effects of BrdU; these negative effects on plant health seemed to be exacerbated by the addition of 5-fluoro-2′-deoxyuridine (5-FdU), a thymidine kinase inhibitor which has been shown to help separate populations of BrdU+ nuclei by FACS and improve quality of Strand-seq libraries^33^. As a consequence, longer feeding periods were not tested.

We isolated putatively G1 BrdU+ nuclei populations from shoot apices of HA412HO stems that were fed with a combination of 1 mM BrdU and 5 µM 5-FdU for 24, 48, or 72 hours (Fig. 1a), and produced test Strand-seq libraries from 32 nuclei from each time point. None of the successfully sequenced Strand-seq libraries from the 24-hour treatment was of sufficient quality (0/26), consistent with the fact that very limited BrdU incorporation can be seen in flow cytometry analyses. Good quality libraries could be recovered from the 48-hour treatment (10/30) and from the 72-hour treatment (18/24). All good-quality nuclei showed that cells underwent only one round of division in the presence of BrdU, indicating that longer incubation times increased recovery of BrdU+ nuclei but did not result in a majority of cells undergoing multiple rounds of division, which would impact the quality of Strand-seq data. Therefore, we selected the 72-hour treatment to generate a full-size Strand-seq dataset. Using an automated piezo-dispensing system to isolate individual nuclei in nanolitre-volume wells^33^, we performed a miniaturized library preparation protocol to extract and fragment DNA, ligate adapters, ablate the BrdU-substituted DNA strand with UV light, and amplify barcoded library fragments by PCR before Illumina sequencing (see Methods). This yielded 173 good-quality HA412HO Strand-seq libraries with an average of 0.0045X genome-wide depth of coverage. While individual sunflower Strand-seq libraries had lower coverage and complexity than human ones (Table S1), this was counterbalanced by sequencing more nuclei than in a regular human Strand-seq experiment. The resulting dataset had 0.77X depth of coverage in total, comprising libraries of sufficient quality for all standard Strand-seq analyses (e.g., detection of chromosomal inversions and SCEs).

Mapping of sunflower HA412HO Strand-seq data to the corresponding reference genome assembly, HA412HOv2^26^, produced clear directional patterns, allowing us to distinguish Watson and Crick strands (Fig. 1b). To assess the quality of our Strand-seq data, and their usefulness to characterize chromosome structure, we then mapped the HA412HO Strand-seq data to the genome assembly for another sunflower cultivar, HA89^26^. HA412HO and HA89 carry opposite orientations of a large (∼25 Mbp), complex inversion on chromosome 5 that is known to be important for adaptation in wild sunflowers^34^ and to control seed pericarp strength (a trait that can affect resistance to insect herbivory) in cultivated sunflower^35^. HA412HO Strand-seq reads accurately detected the inversion region in the HA89 genome assembly, and were able to capture the structure of the region, which is composed of two inversions separated by a non-inverted region^34,35^ (Fig. 2a). Strand-seq data also detected another, smaller inversion on chromosome 5 in HA89, which was confirmed when the two genome assemblies were aligned to each other (Fig. 2b). This demonstrates that Strand-seq is an efficient approach to detect chromosomal inversions in plant genomes, as well as, potentially, other structural variants such as translocations and deletions.

**Fig. 2:**
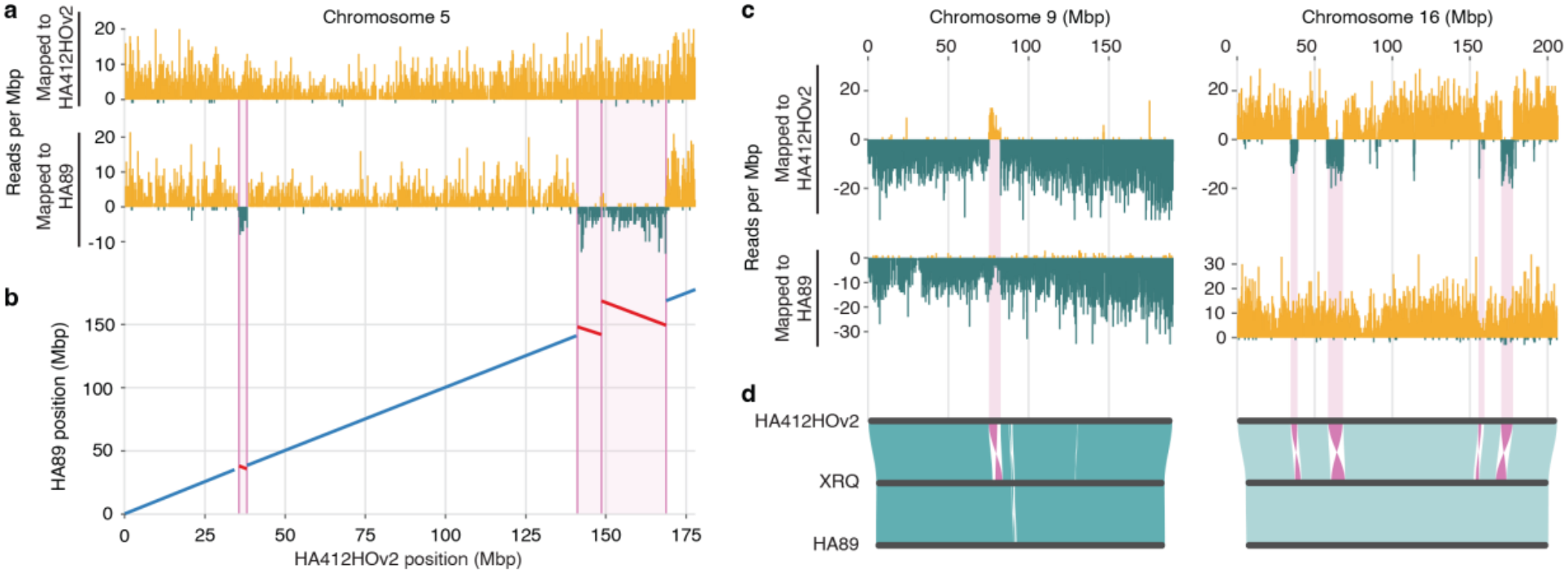
Detection of chromosomal inversions and misorients with Strand-seq. **a**, HA412HO Strand-seq reads mapping to chromosome 5 of the HA412HOv2 (top) and HA89 assembly (bottom). A known complex chromosomal inversion at the end of chromosome 5 is detected when HA412HO Strand-seq data is mapped to the HA89 genome assembly. An additional putative inversion on chromosome 5 is detected around position 35 Mbp. **b,** Alignment between the HA412HOv2 and HA89 assemblies confirms the presence of chromosomal inversions between the two genomes, highlighted in pink. **c,** HA412HO Strand-seq reads mapping to chromosomes 9 and 16 of the HA412HOv2 (top) and HA89 assembly (bottom). The presence of regions where Strand-seq reads map to HA412HOv2 in the opposite orientation with respect to the rest of the chromosome was consistently identified across all libraries that had WW or CC reads at these chromosomes. We did not detect strand switches when Strand-seq reads were mapped to a different sunflower genome assembly, and **d,** no structural variants consistent with those regions were found in comparisons with other sunflower genome assemblies (XRQ and HA89 shown here), consistent with those regions being misoriented in HA412HOv2. Major misorients are highlighted in pink; multiple additional putative misorients can be seen across these two chromosomes (smaller WW region in chr. 9 and CC regions in chr. 16).

Surprisingly, mapping of Strand-seq data to the HA412HOv2 assembly also identified several regions in which reads switched mapping orientation in comparison to the rest of the chromosome (Fig. 2c, Fig. S4). However, since Strand-seq libraries were produced from individuals belonging to the same inbred cultivar as the HA412HOv2 assembly, the expectation is that no structural variants would be detected in the HA412HOv2 assembly, and that Strand-seq reads would map with the same orientation across entire chromosomes. We reasoned that these 88 genomic regions (ranging in size from 770 bp to 11 Mbp, with a total size of 56.4 Mbp) are misoriented in the HA412HOv2 assembly. Re-mapping of the HA412HO Strand-seq data to the HA89 assembly, as well as direct comparison of the orientation of these regions to genome assemblies for HA89 and other cultivars (HanIR_r1, HanPSC8, RHA438, HanXRQv2), is consistent with at least 68 of these regions being misorients in HA412HOv2 (Fig 2c; Table S2). Most of the remaining regions were highly repetitive and could not be directly confirmed. Importantly, none of the 88 regions were detected as misorients when the Strand-seq reads were aligned to a new, greatly improved HA412HOv3 assembly^36^. These results demonstrate the usefulness of Strand-seq in identifying and correcting misassemblies in plant genomes.

We then tested the ability of Strand-seq data to provide scaffolding information for large and repetitive plant genomes such as the sunflower genome. To do so, we divided the HA412HOv2 assembly into 1 Mbp artificial pseudocontigs—simulating a highly fragmented genome assembly—and used Strand-seq data and contiBAIT^37^ to re-scaffold them. Even in this relatively extreme scenario, Strand-seq data could reconstruct the 17 sunflower chromosomes, placing 98.2% of sequences, with the order of pseudocontigs within each chromosome being highly similar to the initial HA412HOv2 assembly despite a handful of large-scale alterations near the telomeres (Fig. 3). Only 7 pseudocontigs (6.3 Mbp in total) were placed in different chromosomes than in the original HA412HOv2 assembly, including two pseudocontigs from chromosome 10 that were placed together in a separate linkage group. Overall, contiBAIT was able to use the directional information in Strand-seq data to perform an accurate re-scaffolding of the simulated contigs used for this analysis. Together, these analyses support the potential of Strand-seq as a tool for analyzing genome structure and structural variation in plants, and to support the generation of highly accurate genome assemblies for large, complex plant genomes. They also reveal the limitations of the current HA412HOv2 genome assembly, one of the two most widely used reference assemblies for sunflower, highlighting the need for a new, more complete version of this assembly^36^.

**Fig. 3:**
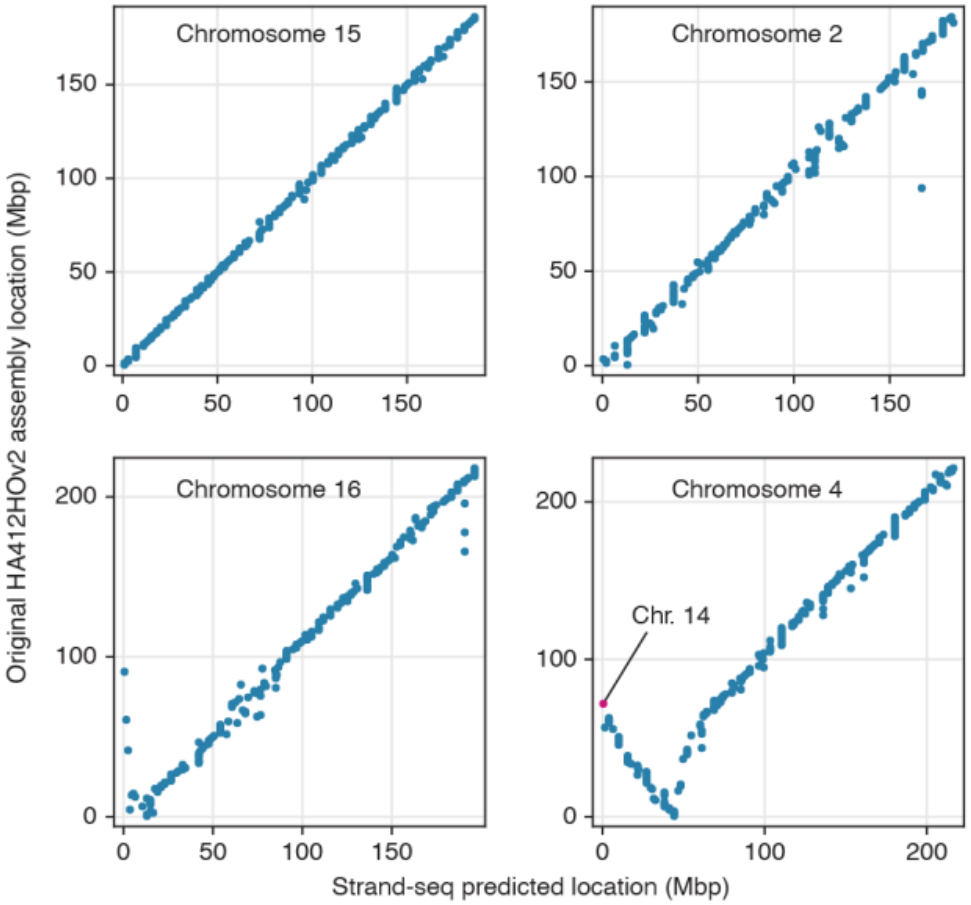
Strand-seq provides long-range information on chromosome organization. Genome dotplots for four representative chromosomes, showing the original HA412HOv2 order of 1 Mbp pseudocontigs compared against the order predicted using Strand-seq (contiBAIT). Dots plotted vertically above each other represent pseudocontigs whose relative order contiBAIT could not distinguish. The terminal inversion on chromosome 4 likely represents a contiBAIT scaffolding error, perhaps due to the small bin size (1 Mbp) chosen for demonstration purposes in this analysis. The red dot indicates a pseudocontig from chromosome 14 incorrectly assigned to chromosome 4.

Finally, we used Strand-seq data to detect patterns of SCEs across the sunflower genome. In 158 sunflower single-cell libraries selected for higher library quality, we detected 1043 SCEs (Fig. 4a). This is equivalent to 6.60 SCEs per cell on average (SD = 3.64), a similar rate to the 3.32-6.84 SCEs previously reported for human wild-type cells^38,39^, which have genomes of a similar size. The rate of SCEs per Mbp was broadly comparable across the 17 chromosomes (mean 0.347 SCEs/Mbp; SD = 0.058). We found only moderate correlation between chromosome size and the number of SCEs per chromosome, unlike in humans^38^, although this is possibly confounded by the smaller variation in size among sunflower chromosomes (Fig. 4b). SCEs were enriched in B compartments (p = 0.032, beta = −2.6, Fig. 4c), consistent with reports from human and mouse^40^. We also found that SCEs were significantly negatively correlated with helitrons (p = 0.0022, beta = −59.9), gene density (p = 0.011, beta = −2.9), and DNA transposons (p = 0.013, beta = −320.5). The sunflower genome is particularly rich in Long Terminal Repeat (LTR) retrotransposons, which constitute >70% of the whole genome and are particularly abundant in pericentromeric B compartments^36^; LTR retrotransposons showed a weak positive correlation with SCEs (p = 0.021, beta = 1.1; Fig. S5). As mentioned earlier, SCEs are one of the possible outcomes of homologous recombination-dependent repair of single- or double-stranded DNA^25,41^. Higher SCE occurrence in B compartments therefore suggests increased levels of DNA damage, likely due to the compacted status of these heterochromatic regions impeding DNA repair or replication^42^. Repetitive sequences, which are abundant in pericentromeric regions, can also interfere more directly with DNA replication, often due to the formation of secondary DNA structures^43^. In particular, LTRs in plant genomes have been found to be enriched in G-quadruplex-forming regions^44,45^, which can stall replication and induce double-stranded DNA breaks^46^. However, the distribution of genomic features along chromosomes is not independent (pericentromeric regions are rich in LTRs, gene-poor, and associated with B compartments; while the density of genes, helitrons, and DNA transposons is higher in A compartments), making it difficult to determine which features are more directly associated with increased SCE occurrence. Consistent with this, when A/B compartment assignment was accounted for, gene density, DNA transposons, and LTRs no longer showed a significant correlation with SCE occurrence. However, helitrons still showed a consistent significant correlation with SCEs (p = 0.0076).

**Fig 4.**
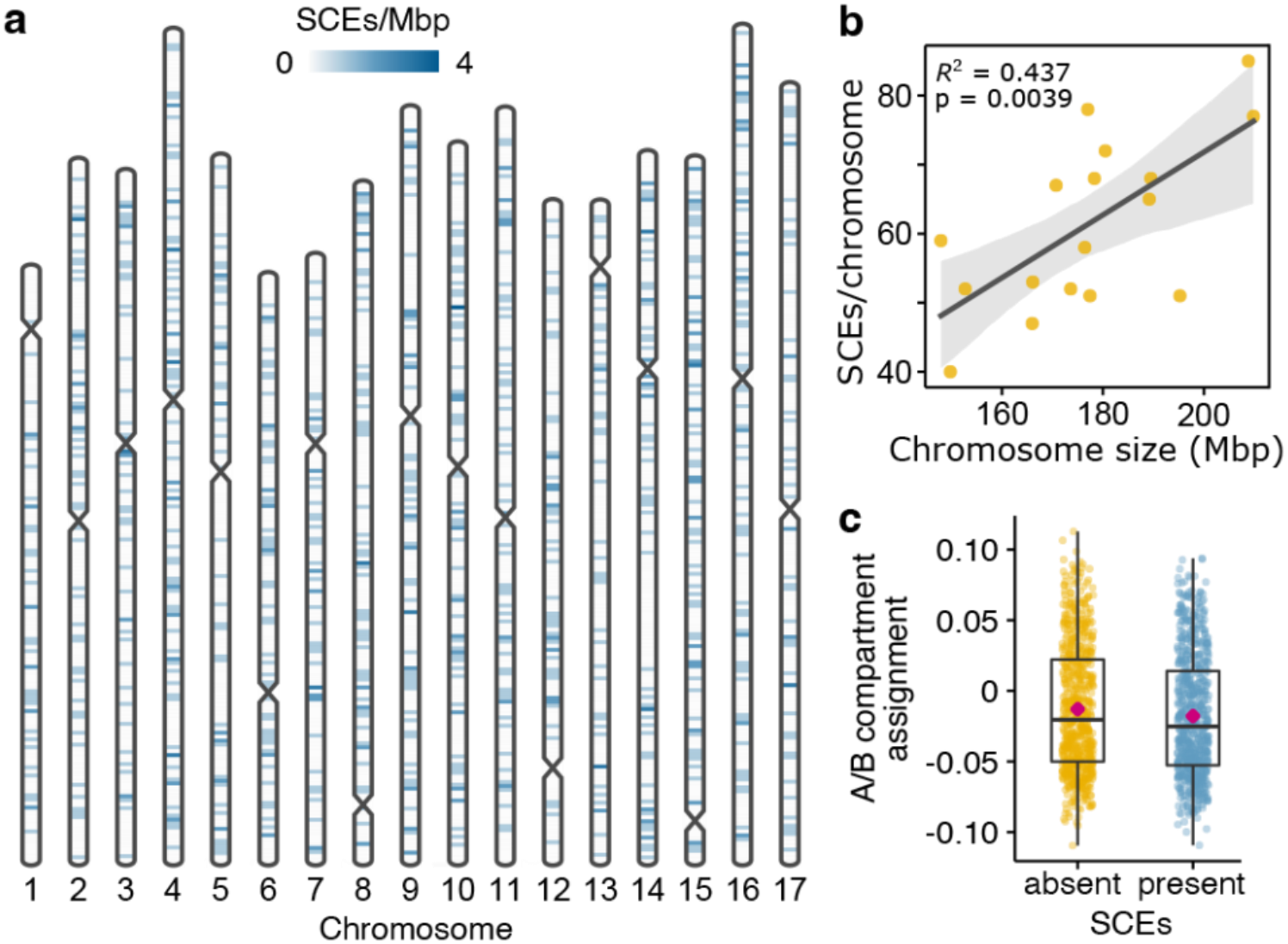
Distribution of SCEs across the sunflower genome. **a**, Positions of 1043 SCEs from 158 cells in the sunflower genome, plotted in 1 Mbp bins. **b,** Correlation between SCE number and chromosome length. Grey shading represents the 95% confidence interval. **c,** Association between SCE occurrence and assignment to A/B compartments in 2 Mbp bins (p = 0.032). Positive values correspond to A compartment assignment. Box plots show the median, box edges represent the 25^th^ and 75^th^ percentiles, whiskers represent the maximum/minimum data points within 1.5x interquartile range outside box edges. Purple diamonds represent mean values.

## Conclusions

Here, we show for the first time that Strand-seq can be successfully applied in plants. By feeding BrdU directly to sunflower stems and isolating BrdU+ nuclei from shoot apices, we developed a straightforward *in planta* approach that bypasses the need to establish cell cultures to incorporate BrdU. Our results demonstrate that plant nuclei obtained in this way can be processed into Strand-seq libraries of sufficient quality to recover chromosome-wide directional information. This is an important advance, because it makes available to plant genomicists a technique and a set of unique applications that have thus far been limited to animal cell cultures and yeast^11,25,47^.

A limitation of the current implementation of plant Strand-seq is the relatively low rate of incorporation of BrdU, which required us to combine multiple shoot apical meristems from the same genotype to obtain enough clean, non-aggregated BrdU+ nuclei. Strand-seq applications that require dozens or hundreds of Strand-seq libraries from the same genotype (e.g., genome assembly, phasing) are therefore best suited to species and genotypes for which multiple genetically equivalent shoots can be obtained: inbred lines, clonally propagated material, or branched individuals. For these applications, species in which the quantity of meristematic tissue or the quality of nuclei suspensions is limiting will require further optimization of BrdU incorporation and nuclei isolation protocols. By contrast, nuclei from multiple individuals could simply be pooled when multiple individuals within or across populations can be studied simultaneously (e.g., for structural variants or DNA damage). Finally, we recognize that the nanolitre dispensing system used for library preparation is not yet universally available: in practice, we expect that first-time users of plant Strand-seq will either adapt the similar microlitre library preparation protocol^47,48^, partner with a laboratory that has a nanolitre dispensing system, or explore the latest split-and-pool Strand-seq approach^40^.

Plant Strand-seq produced high-resolution information on genome structure in sunflower, detecting inversion variants between sunflower cultivars and revealing misoriented regions in an existing reference assembly. To date, methods for inversion genotyping and discovery in plants have primarily relied on long read genome assemblies^49^ or on diverged haplotype blocks^34^. However, these approaches have limitations: generation of multiple high-quality genome assemblies is still prohibitive for many species, and inversions are often flanked by repetitive regions^49,50^ that can interfere with assembly accuracy; and only older/more divergent inversions can be detected from their haplotype patterns. Strand-seq represents a sensitive, high-throughput alternative for structural variant detection in plants.

We also used Strand-seq data to accurately re-scaffold a sunflower genome assembly. This confirms, as previously demonstrated in animal systems, that Strand-seq provides orthogonal information that complements other scaffolding approaches (such as Hi-C, optical maps, and genetic maps) for the generation and validation of highly accurate genome assemblies^36^. We note that Strand-seq may be particularly well-suited to the assembly of plant genomes with large and highly repetitive chromosomes, since Strand-seq’s scaffolding information is nearly independent of genomic distance. For heterozygous individuals, Strand-seq could be used to phase small variants genome-wide^51^ or even to generate diploid genome assemblies that reconstruct homologous chromosomes separately^52^. However, several Strand-seq analysis tools were built specifically for human genomes and may need to be adapted for plants^52,53^; for example, no suitable Strand-seq tools currently exist for polyploid genomes.

In addition to revealing genome structure, Strand-seq provides a direct way to map genome-wide patterns of sister chromatid exchanges. Using our sunflower dataset, we generated what is, to our knowledge, the most comprehensive map of SCEs in a plant genome to date. The association between SCE occurrence and B compartments is complex and could be the result of several processes. It could be linked to spontaneous double-strand breaks (repaired by homologous recombination) in B compartments^40^, or the presence of very late replicating regions in B compartments^54^ such that the resolution of leftover replication forks generates SCEs^55^. We also cannot exclude that the distribution of SCEs may be influenced by LTR-rich, repetitive, heterochromatic DNA, which is enriched in B compartments and which is known to pose special challenges to DNA replication^42–44^. More broadly, genome-wide SCE maps could provide a useful readout of how DNA damage and repair vary across plant genomes, and how these patterns are affected by genotype, genome structure, and environmental factors. It should be noted, for example, that the patterns and incidence of SCEs that we observed could have been influenced by the BrdU and 5-FdU treatments themselves, as they induced visible stress on sunflower tissues and cell suspensions. Understanding the distribution of DNA damage and repair may be particularly important in plants, as these processes can generate novel mutations; unlike in animals, plants generate new organs continuously from somatic lineages maintained in meristems, which also give rise to germlines. As a result, mutations or structural changes that occur during mitotic division can be transmitted to gametes, propagated in clones, or retained in long-lived meristematic tissues.

In conclusion, our results establish Strand-seq as a useful addition to the plant genomics toolkit and open the way for its application to genome assembly, structural variation discovery, phasing, and genome-wide analyses of DNA damage and repair in plants.

## Methods

### Plant growth and cell cultures

Seedlings of sunflower cultivar HA412HO^56^ were germinated and grown in Sunshine Mix #4 (Sun Gro Horticulture, Vancouver, Canada) at room temperature with 14-hour day length supplemented with fluorescent grow lights (300 µmol/m^2^/sec). Sunflower cell cultures used for BrdU incorporation tests were obtained from leaf tissue from 3-week-old HA412HO seedlings germinated on ½ MS^57^ agar media. Cell suspensions were obtained by growing friable callus in liquid media under agitation. See the Supplementary Methods for details on the generation of cell cultures and suspensions.

### Bromodeoxyuridine (BrdU) incorporation

Shoots and roots were collected from plants once the first pair of true leaves were fully expanded. Shoots were placed in flasks (six shoots/flask) with their cut extremities immersed in 6 mL of BrdU solution. The terminal ∼1 mm tips of roots were cut and submerged in BrdU solution. BrdU concentrations of 0.2 mM or 1 mM were tested, with or without 5-fluorodeoxyuridine (5-FdU) at concentrations of 1 µM or 5 µM. Control shoots and root tips were fed with sterile water. Samples were incubated for 24, 48 or 72 hours at 20-22 °C with 40-60% relative humidity in the dark to allow cell division and incorporation of BrdU. Root tips were incubated on a horizontal shaker at 50 rpm to maintain oxygenation of the solution. Cell suspensions were treated with combinations of BrdU (0.05, 0.1, 0.2, and 1 mM) and 5-FdU (0 or 1 µM) for 24, 48, or 72 hours.

### Isolation of BrdU+ plant nuclei

The choice of a suitable nuclei isolation buffer was critical to obtain a clean flow cytometry signal, with well-defined G1/G2 peaks and low background signal^58,59^. Three different nuclei isolation buffers were tested for extraction from plant tissue (shoot and root apices; Fig. S6). The best results were obtained following Galbraith *et al.* 1983^60^, using a modified mammalian nuclei isolation buffer^61^ (NIB; 15 mM Tris-HCl pH 7.5, 2 mM EDTA, 0.5 mM EGTA, 80 mM KCl, 10 mM NaCl, 0.1% (v/v) β-mercaptoethanol, 1% Triton X-100, 0.2 mM spermine, 0.5 mM spermidine, PVP-40 1%, 0.1% phenylmethylsulfonyl fluoride). PVP-40 1% was included to prevent oxidation of phenolic compounds and Triton X-100 1% was added to facilitate release of nuclei from cells, prevent clumping, and avoid the attachment of debris to the nuclei during the mechanical disruption of the tissue sample^59^. All steps were carried out on ice and with prechilled consumables, unless noted. All buffers were filter-sterilized using a 0.2 µm PES filter membrane; PVP-40, β-mercaptoethanol, phenylmethylsulfonyl fluoride, and formaldehyde were added post-filtration. Wide-bore pipette tips were used for handling nuclei suspensions, to avoid damaging them. Approximately 30 mg of tissue were chopped with a razor blade in the presence of 1 mL of NIB for 1-2 minutes, in a petri dish placed on a prechilled aluminum block. The suspension was gently swirled for ∼3-5 minutes to allow the release of nuclei, transferred to a pre-wetted 40 µm pluriStrainer Mini (pluriSelect Life Science, Leipzig, Germany), and filtered into a 1.5 mL Protein Lo-Bind microcentrifuge tube (Eppendorf, Hamburg, Germany). An additional 0.5 mL of NIB were used to rinse the petri dish and filter. The nuclei were pelleted at 200 x g for 5 minutes in a refrigerated swinging bucket centrifuge and most of the supernatant was removed, leaving 100 μL of volume to avoid disturbing the nuclei pellet. Nine hundred µL of wash buffer (15 mM Tris-HCl pH 7.5, 2 mM EDTA, 0.5 mM EGTA, 80 mM KCl, 20 mM NaCl, 0.1% (v/v) β-mercaptoethanol, 0.2 mM spermine, 0.5 mM spermidine, 0.1% Triton X-100, 1% PVP-40) were added and the sample was gently mixed by inversion. The wash was repeated once more with 900 µL of wash buffer, and the nuclei were re-pelleted and resuspended in 900 μL of fixing buffer (wash buffer plus formaldehyde 2% v/v). The nuclei were fixed for 20 minutes on ice and the formaldehyde was then quenched by adding 110 μL of 2.5 M glycine (final concentration of 225 mM) and incubating the nuclei suspension for 20 minutes. After two rounds of washes with wash buffer, the nuclei pellet was suspended in 1 mL WB + 0.2 mg of PureLink RNase A (Thermo Fisher Scientific, Waltham, Massachusetts, United States) and incubated at room temperature for 30 minutes. Alternative treatments for fixation, nuclei isolation, and nuclei staining were tested and produced nuclei populations of inferior quality (Fig. S7). See Supplementary methods for details of nuclei isolation from cell suspensions.

An aliquot of the nuclei suspension was diluted 1:5 in fresh wash buffer containing Hoechst 33258 (5 µg/mL final concentration) and incubated for 30 minutes on ice. Propidium iodide was then added (5 µg/mL final concentration) and the samples were incubated for 60 minutes on ice before being injected into an Attune NxT flow cytometer (Fisher Scientific, Waltham, MA, USA) at the UBC Flow Cytometry Core (Vancouver, BC, Canada) or a Fortessa II flow cytometer (BD Biosciences, Franklin Lakes, NJ, USA) at the BC Cancer Research Center Flow Cytometry Core (Vancouver, BC, Canada) to determine the presence of putative BrdU+ nuclei (Fig 1A, S1-3).

### Strand-seq library construction and sequencing

Samples obtained from sunflower stem apices fed with 1 mM BrdU and 5 µM 5-FdU were sorted with a FACSAria Fusion (BD Biosciences, Franklin Lakes, NJ, USA) to isolate the BrdU+ nuclei. Pilot libraries were prepared from samples that were fed for 24, 48, or 72 hours, to determine the treatment length that would maximize the yield of BrdU+ nuclei while minimizing the occurrence of cells undergoing multiple rounds of division in the presence of BrdU. The sorted nuclei were dispensed and prepared for Strand-seq libraries using a variant of the OP-Strand-seq protocol as previously described^33,62^. In brief, PCR primers with dual combinatorial barcodes were dispensed into the open, nanoliter-volume wells of a 72×72 SmartChip nanoarray (Takara Bio, Shiga, Japan), which was left to dry before library preparation. A single nucleus was dispensed into each well and incubated at 72 °C for 10 min to break formaldehyde crosslinks; for the final sample (72 hours), 336 nuclei were dispensed in total, plus four no-nucleus controls. After treating the nuclei with a heat-labile protease (Qiagen, Venlo, the Netherlands) to release and clean genomic DNA (50 °C for 15 min, 80 °C for 15 min), the DNA was fragmented with AluI and HpyCH4V restriction enzymes (NEB, Ipswich, MA, USA) while simultaneously A-tailing with Hemo KlenTaq (37 °C for 30 min, 60 °C for 20 min; NEB). As previously described^62^, sequencing adapters were ligated overnight at 16 °C using Codexis ligase (Codexis, Redwood City, CA, USA), followed by UV treatment (365 nm for 150 s at approximately 25.5 mW/cm^2^), and a second protease treatment (Table S4). The resulting libraries were amplified with 12 PCR cycles using KAPA HiFi HotStart polymerase (Roche, Basel, Switzerland). Libraries were pooled and cleaned with 1.8X AMPure beads (Beckman Coulter, Brea, CA, USA). Two rounds of gel-size selection were performed to retain 250-600 bp fragments and remove residual adapters. Size-selected libraries were quantified on a Qubit fluorometer and 2100 Bioanalyzer (Thermo Fisher Scientific, Waltham, MA, USA; Agilent, Santa Clara, CA, USA) and sequenced with 75 bp paired-end reads using a mid-output kit on a NextSeq 550 instrument (Illumina, San Diego, CA, USA).

### Alignment and QC of Strand-seq data

To align Strand-seq libraries to the HA412HOv2, HA89^26^, and HA412HOv3 assemblies^36^, sequencing adapters were trimmed with Cutadapt^63^ before mapping reads with NextGenMap^64^. Unmapped reads and reads with mapping quality less than 10 were removed, and duplicate reads were marked. Strand-seq library quality was assessed based on visual inspection of reads mapped to the HA412HOv2 assembly, as available software for automated quality control is specific for human samples^65^. Libraries were classified as good quality, poor quality, or empty. Good-quality libraries underwent only one round of division in the presence of BrdU, and had an even depth of coverage across the genome. Poor quality libraries typically reflect problems with BrdU incorporation rather than, for example, biased GC content, which is assessed separately. Poor quality libraries can be due to sorting of BrdU- nuclei or cells with less (both strands present for majority of chromosomes) or more than one round of cell division (which would appear as deletions in genomic regions where both strands incorporated BrdU and were degraded by UV treatment). Libraries were considered empty if only a few reads were generated.

### Inversion and misorient detection

Chromosomal inversions on chromosome 5 between HA412HO and HA89 were identified by visual inspection of HA412HO Strand-seq reads mapped to the two genome assemblies. InvertypeR^66^ was used to detect putative misorients in the HA412HOv2 assembly. While InvertypeR was originally developed as an inversion caller, it can also be used to identify both large and small regions of the genome with anomalous Strand-seq directionality (relative to their neighbours) and then assess the likelihood of a region being misoriented (e.g., a contig). InvertypeR v1 was run using the 173 good-quality HA412HO Strand-seq data libraries aligned to the HA412HOv2 genome assembly, with discover_breakpointr_inversions = T, adjust_method = ‘all’. As Ha412HO is a highly homozygous inbred cultivar, and therefore not likely to carry a heterozygous inversion, it was treated as a haploid sample, interpreting any “haploid inversion” called by InvertypeR as a misoriented sequence in the genome assembly. We provided InvertypeR with a soft mask BED file consisting of the coordinates of the largest misorients on chromosome 16, which were identified through visual inspection of mapped Strand-seq reads, because we found that these exceptionally large misorients prevented InvertypeR from aggregating reads from the entire dataset into composite files. We obtained the soft mask coordinates by making a rough estimate of the boundaries of these large misorients in the genome browser before running InvertypeR. Reads in soft-masked regions are still used for calling misorients.

InvertypeR assigns a posterior probability to inversion/misorient calls based on the number and orientation of aligned Strand-seq reads. A directional misorient call was considered valid if it had a posterior probability of at least 95%, which in practice corresponded to between 19 and 22,299 reads supporting called misorients, with 0-9.8% of reads supporting the non-misorient reference orientation. Examining the misorients in a genome browser confirmed that each one corresponds to a local reversal of the aligned orientation of Strand-seq reads, as expected (Fig. S4).

We used the alignments between the HA412HOv2, HA89, and XRQv2^4^ genome assemblies generated by Huang et al.^26^ using SyRI v1.6.3^67^ and MUMmer v4^68^ to investigate the putative misoriented regions in HA412HOv2 identified by InvertypeR. We also aligned the assemblies to each other using AnchorWave v1.2.2^69^ and Minimap2^70^ with the asm10 parameters. We considered the misorient calls well-supported if the alignments showed that the corresponding region in at least two other assemblies had the opposite orientation to HA412HOv2, and/or if manual examination of the Hi-C heatmap for HA412HOv2 suggested the region was misoriented. We considered the misoriented calls poorly-supported if at most one assembly had the opposite orientation and there was no support from Hi-C.

### Scaffolding with Strand-seq

contiBAIT (v1) is a fast Strand-seq-based tool specifically designed for scaffolding fragmented haploid assemblies from non-model organisms ^37^. For the artificial scaffolding analysis of the HA412HOv2 assembly, we first broke the assembly into arbitrary 1 Mbp bins (pseudocontigs). Then, we used contiBAIT and the 173 good-quality Strand-seq libraries to cluster, orient, and order them with 12 iterations (cluster/recluster=12), arbitrarily retaining only pseudocontigs with at least 15 aligned reads.

### SCE detection

We used a sliding window approach with large, 5 Mbp windows to detect SCEs. Large windows allowed us to identify SCEs while ignoring small local variations in strand state due to BrdU incorporation artefacts or sequence alignment errors. Because the windows slide along chromosomes to identify optimal SCE breakpoints, a large window size nevertheless permits high genomic resolution for SCEs. Specifically, we ran breakpointR^71^ with windowsize=5000000, binMethod=“size”, and background=0.15 on the 173 good-quality Strand-seq libraries aligned to the HA412HOv3 assembly, providing the coordinates of the 6 residual strand switches as a mask file to prevent them being detected as breakpoints^36^. We removed all pairs of breakpoints within 5 Mbp in the same cell, since such events are unlikely to result from SCEs but often arise from BrdU incorporation artefacts. Finally, we repeated Strand-seq QC on all libraries with >10 SCEs, and removed 15 libraries of marginal qualitybased on visual inspection. These libraries typically had several breakpoints within Watson-Crick regions that arise from slightly more than 1 cell division in the presence of BrdU, which creates apparent deletions that breakpointR struggles to distinguish from SCEs. These small apparent deletions do not interfere with the misorient and scaffolding analyses (above). For plotting SCE density across the HA412HOv3 assembly, we extracted the midpoints of the genomic coordinates for each SCE and grouped these into fixed, non-overlapping 1 Mbp bins.

To determine associations between SCE occurrence and different genomic features, each chromosome was divided into fixed 2 Mbp bins, to match the resolution of existing A/B compartment assignments for HA412HOv3^36^. Bins were classified as either having an SCE or not (present/absent) based on whether they contained SCE midpoints (as above). For each 2 Mbp window, we calculated the fraction of base pairs annotated as each repeat category (combining the EDTA LTR categories: Copia, Gypsy, and other LTRs). We then tested whether the distribution of the fraction of repeat types, gene density, and the A/B compartment assignment value differed significantly between windows with SCEs present versus absent using multiple generalized linear mixed models (fitted in R with glmmTMB; formula: sce_presence ∼ repeat_fraction + (1|chrom), family = binomial). To determine whether associations between SCE occurrence and individual genomic features were independent of their distribution across A/B compartments, we fitted additional models including both the genomic feature of interest and the A/B compartment assignment as fixed effects. For these comparisons, we removed ∼2.5 Mbp of telomeric regions from each chromosome end because poor read mapping and large analysis bins prevented SCE detection at the ends of the chromosomes. Gene and repeat annotation, as well as A/B compartment assignments, for HA412HOv3 are described in Gonzáles Segovia *et al.*, 2026^36^.

## Data access

Strand-seq libraries are available from the NCBI Sequence Read Archive under BioProject PRJNA1566290. Analysis scripts can be found at github.com/vincent-hanlon/plant-strandseq-sces.

## Author contributions

MT, LHR, PML conceptualized the study; DRM, VCTH, ACD, YW, DDC, MT adapted Strand-seq for plants and generated the sunflower Strand-seq data; VCTH, CE, EGGS, DRM analyzed the data; MT, LHR, PML provided supervision and funding; MT, VCTH, DRM wrote the manuscript, with contributions from all authors.

## Acknowledgements

This work was supported by an NSERC Discovery Grant to MT (RGPIN-2023-03344) and LHR (RGPIN-2022-03002), a New Frontiers in Research Fund grant (NFRFG-2022-00078) to MT and LHR, and a CFI-JELF award to MT (028965). Strand-seq work in the Lansdorp lab is funded by grants from Genome Canada, Genome BC (323ECC), the B.C. government and the B.C. Cancer Foundation as well as grants from the Canadian Institutes of Health Research (PJT-159787 and PWUZ GR028457), the Canada Foundation for Innovation (40044 and 43153) and the U.S. National Institutes of Health (U24 HG007497 RPPR). VCTH is supported by a Herchel Smith postdoctoral fellowship, a UK Ember fellowship, the Isaac Newton Trust – School of Biological Sciences Seed Fund, and the Gatsby Foundation. We thank current and past members of the Terry Fox Flow Cytometry core facility for excellent technical support with sorting of nuclei. We thank Trang Nguyen, Mianne Lee and Tiffany Leung, the other current members of the Strand-seq core facility (https://www.bccrc.ca/dept/tfl/services/strand-seq-core) for efficient data production and expert technical assistance, and Winnie Cheung and Natalia Bercovich for technical assistance.

