## Supplementary material for "Plant Strand-seq resolves fine-scale genome structure and reveals genome-wide patterns of sister chromatid exchanges"

### Supplementary methods

***Sunflower Cell Cultures.*** Ha412HO seeds were surface sterilized with 15% bleach (Clorox Original Concentrated Bleach, Oakland, CA, USA) for 30 minutes followed by several rinses in sterile distilled water. The seed pericarp was removed, and the seeds were again sterilized with a solution of 1% Plant Preservative Mixture (Plant Cell Technology, Washington DC, USA) and 5% bleach for 5 minutes before rinsing three times in autoclaved distilled water. Finally, seeds were hydrated in sterile distilled water for 60 minutes and blot dried before placing on ½ strength MS medium[1] (M404; PhytoTech Labs, Lenexa, KS, USA) with 0.5% (w/v) agar (A1000, PhytoTech Labs) in culture vessels. Seedlings were grown for 3-4 weeks until several pairs of true leaves and internodes had developed.

Explants were prepared from roots, leaves, and internodes under sterile conditions to test which tissue could produce suitable friable callus. The explants were grown on a base medium (MS basal salts, 2% sucrose, 0.5% agar, pH 5.8) and exposed to a combination of growth regulators to determine the most effective combination and concentration of growth regulators for callus formation: 2,4-Dichlorophenoxyacetic acid (2,4D; PhytoTech Labs, Lenexa, KS, USA) in different concentration, by itself or combined with 1-Naphthaleneacetic acid (NAA; PhytoTech Labs) or Indole-3-acetic acid (IAA; PhytoTech Labs; Table S3). The cultures were kept in darkness at room temperature (25 ± 3 °C) and subcultured every four weeks. The experiments were conducted in three replicates with 30 explants per tissue type. Measurements were taken after 8 weeks of growth.

**Table S3. Plant growth regulator combinations to form friable callus.** Different combinations of growth regulators tested to obtain friable callus from sunflower explants are identified as “FC” followed by a progressive number.

| | | | **NAA (mg/L)** | | | | **IAA (mg/L)** | | | |
|---|---|---|---|---|---|---|---|---|---|---|
| | | **0** | **0.25** | **0.5** | **1.0** | **2.0** | **0.25** | **0.5** | **1.0** | **2.0** |
| **2,4D (mg/L)** | **0.25** | FC1 | FC2 | FC3 | FC4 | FC5 | FC6 | FC7 | FC8 | FC9 |
| | **0.5** | FC10 | FC11 | FC12 | FC13 | FC14 | FC15 | FC16 | FC17 | FC18 |
| | **1.0** | FC19 | FC20 | FC21 | FC22 | FC23 | FC24 | FC25 | FC26 | FC27 |
| | **2.0** | FC28 | FC29 | FC30 | FC31 | FC32 | FC33 | FC34 | FC35 | FC36 |

Only sunflower roots and leaves were able to form callus. Internode tissue showed vitrification, oxidation and death under all conditions. Callus formation in the presence of growth regulator combinations either did not occur or was observed at very low rates, showing limited growth, compact texture and severe oxidation. In contrast, using a lower concentration of 2,4D (1.0 mg/L) resulted in friable calluses. Therefore, we used callus formed explant cultured in media containing 1.0 mg/L 2,4D to establish cell suspensions.

***Cell suspensions.*** Cell suspension cultures were initiated in five liquid media that had shown promise in preliminary tests. This included a basic MS20 media (1x MS basal media + 20 g/L Sucrose), and four MS20-based media containing different combinations of growth regulators: C1 (2,4-D 1.0 mg/L and NAA 2.0 mg/L); R1 (BAP 0.5 mg/L + NAA 1.0 mg/L), R2 (BAP 0.5 mg/L + NAA 2.0 mg/L), and R3 (BAP 2.0 mg/L + NAA 1.0 mg/L ). Approximately 0.5 g of friable callus were inoculated into 25 ml of each liquid media and kept shaking at 130 rpm at 22 ± 1 ºC, under constant cool-white fluorescence light with a total irradiance of 24 $\mu mol/m^2/s^1$. Media C1 and MS20 consistently produced more robust growth of cell suspensions. We consistently observed organogenesis in cell cultures derived from root callus, with production of roots in liquid culture. This suggests that the original callus culture may have not become truly undifferentiated, as once auxins (NAA) was added or 2,4D was removed the tissue readily reverted to its original state. In contrast, leaf derived callus produces single dividing cells when grown in liquid cultures. Therefore, we used cell suspension obtained from leaf callus and grown in MS20 and C1 media to test BrdU incorporation and nuclei isolation.

***BrdU incorporation in cell suspension.*** Sunflower cell suspensions were cultured until they reached an exponential growth phase. Five ml of cell suspension were incubated with combination of 0.05, 0.1, 0.2, or 1 mM 5-bromo-2'-deoxyuridine (BrdU), with or without 1 µM 5-Fluoro-2'-deoxyuridine (5-FdU), for 24, 48, or 72 hours. Cell culture aggregates made up the majority of culture, which could have reduced the efficiency of BrdU incorporation. We attempted to separate cell aggregates by slowly passing the cell suspension several times through a 30-gauge needle or by repeatedly inverting the culture flask; however, that resulted in excessive cell damage, and this procedure was not performed before nuclei isolation for flow cytometry.

***Nuclei isolation from cell suspensions.*** Cell suspensions were centrifuged for two minutes at 100 x g. The cell pellet was washed with 1 mL of cold NIB (15 mM Tris-HCl pH 7.5, 2 mM EDTA, 0.5 mM EGTA, 80 mM KCl, 20 mM NaCl, 0.1% (v/v) β -mercaptoethanol, 0.2 mM spermine, 0.5 mM spermidine, 0.1% Triton X-100, 1% PVP-40) and centrifuged again. The cells were resuspended in 1 mL of NIB and transferred to a 5 mL Dounce homogenizer. Another volume of lysis buffer was added, and the cells were ground with a Teflon tight pestle until the resistance subsided. The supernatant was filtered through a 20 µm cell strainer (pluriStrainer; pluriSelect, Leipzig, Germany). The samples were centrifuged at 200g x for 5 minutes in a refrigerated (6-8 °C) swinging bucket centrifuge, and the supernatant was removed, leaving approximately 100 µL of volume. Additional 900 µL of wash buffer (15 mM Tris-HCl (pH 7.5), 10 mM NaCl, 80 mM KCl, 2 mM EDTA, 0.5 mM EGTA, 0.1% (v/v) β-mercaptoethanol, 0.1% Triton X-100, 0.2 mM spermine, and 0.5 mM spermidine) were added; the samples were then resuspended by inversion, centrifuged, and washed again. The nuclei were fixed by adding 900 µL of fixing buffer (Wash buffer + formaldehyde 2% v/v final concentration) and incubating on ice for 20 minutes, before adding 110 µL of 2.5 M Glycine to quench the formaldehyde. The nuclei were washed once more and then resuspended to 1 mL in wash buffer containing 10 µL RNase A (20 mg/mL). The samples were stored overnight at 4 °C and then diluted 1:5 in fresh wash buffer with 5 µg/mL of Hoechst 33258. After 30 minutes of incubation on ice, 5 µg/mL of propidium iodide were added. After an additional 30-60 minutes of incubation, samples were injected for flow cytometry (see Methods in the main text).

### Supplementary figures

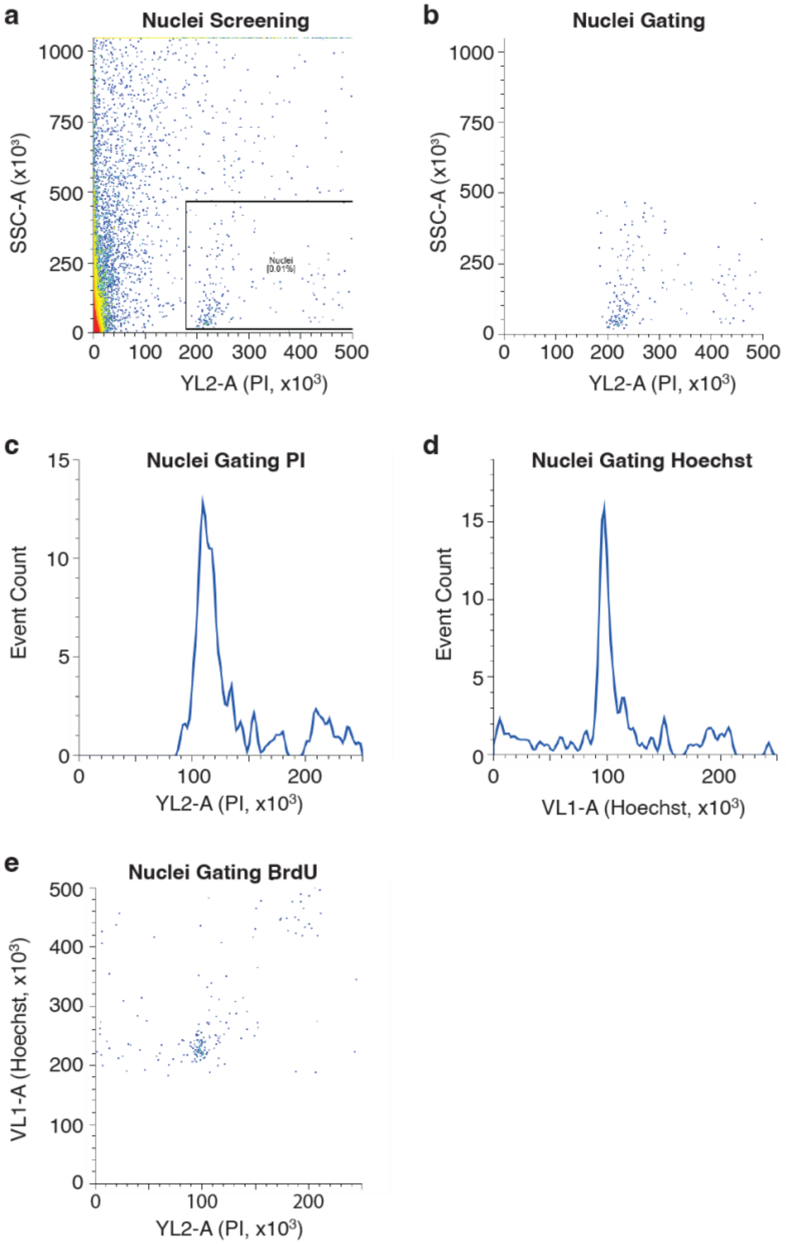


**Figure S1. Flow cytometry for sunflower nuclei from BrdU-treated cell suspension.** Sunflower callus was cultured for 4 weeks in 25 mL C1 media. The culture was split into 5 mL aliquots. Cells were inoculated with 200 µM BrdU and 1 µM 5-FdU and cultured for 72 hours. Nuclei were then isolated from sunflower cell suspensions and analyzed by flow cytometry, after being sequentially stained with 5 µg/mL of Hoechst 33258 and PI. The sample was screened for sign of incorporation on an Attune NxT Flow Cytometer (Thermofisher). **a,** Nuclei were primarily gated by PI x SSC-A. **b,** Gated nuclei were visualized on PI x SSC-A. **c,** PI histogram of nuclei. **d,** Hoechst histogram of nuclei. **e,** Nuclei were visualized on PI x Hoechst plot for potential BrdU incorporation. No clear signal of incorporation was found after 72 hours.

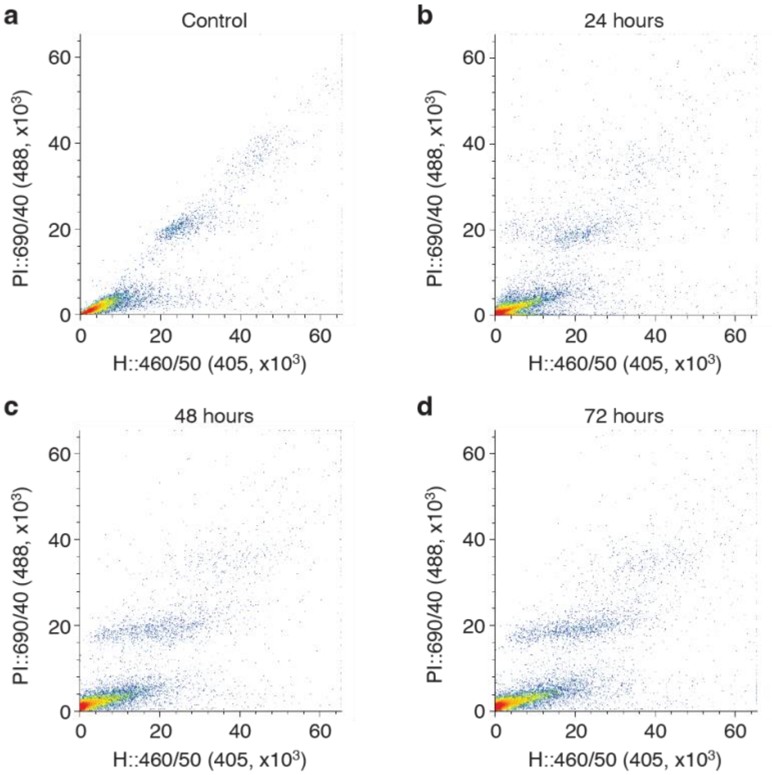


**Figure S2. Flow cytometry for sunflower nuclei from BrdU-treated roots.** Nuclei isolated from ~1 mm root tip of untreated root explants (control) (**a**) and root explants treated with a 1 mM BrdU + 5 µM FdU solution for 24 hours (**b**), 48 hours (**c**), and 72 hours (**d**). To distinguish potential BrdU+ nuclei, the BrdU treated nuclei were mixed 1:1 with untreated nuclei (+/-); Hoechst fluorescence should be quenched in BrdU+ nuclei relative to the untreated nuclei. Only limited levels of potential BrdU incorporation were detected.

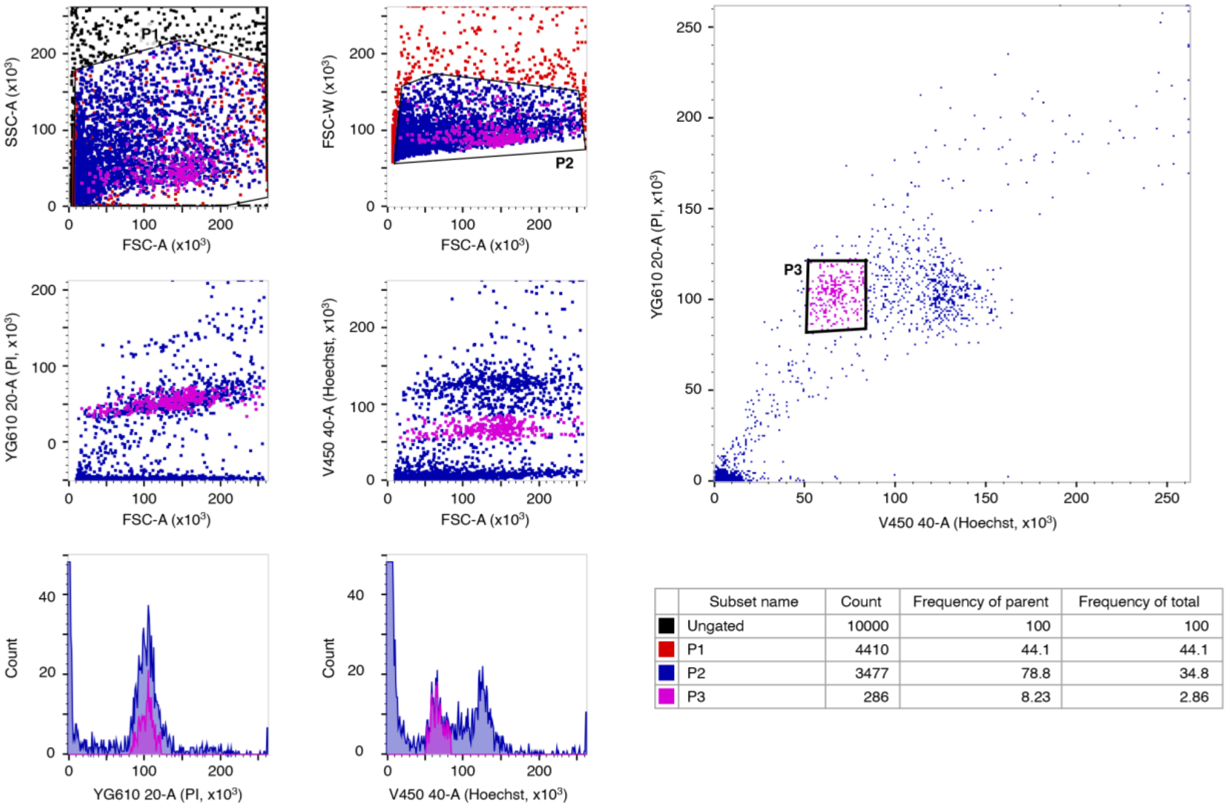



| | Subset name | Count | Frequency of parent | Frequency of total |
|---|---|---|---|---|
| | Ungated | 10000 | 100 | 100 |
| | P1 | 4410 | 44.1 | 44.1 |
| | P2 | 3477 | 78.8 | 34.8 |
| | P3 | 286 | 8.23 | 2.86 |

**Figure S3. Fluorescence-activated nuclei sorting of BrdU+ nuclei for production of Strand-seq libraries.** Sunflower seedlings of cultivar Ha412HO were grown until the $2^{nd}$ pair of leaves began developing. The roots were excised and seedlings were placed into beakers with their cut hypocotyls submerged in either water (negative control) or 1000 µM BrdU + 5 µM 5-FdU. A negative control (without BrdU) and a 72 hour BrdU treatment were started on the same day (day 0). Nuclei were isolated from all treatments on the same day. The nuclei were transferred to BCCRC Terry Fox Labs for BrdU+ sorting. The control sample was run to set up the primary debris gates (P1/P2). Putative BrdU+ nuclei from a 72-hour exposure were gated (P3), sorted, and sequenced.

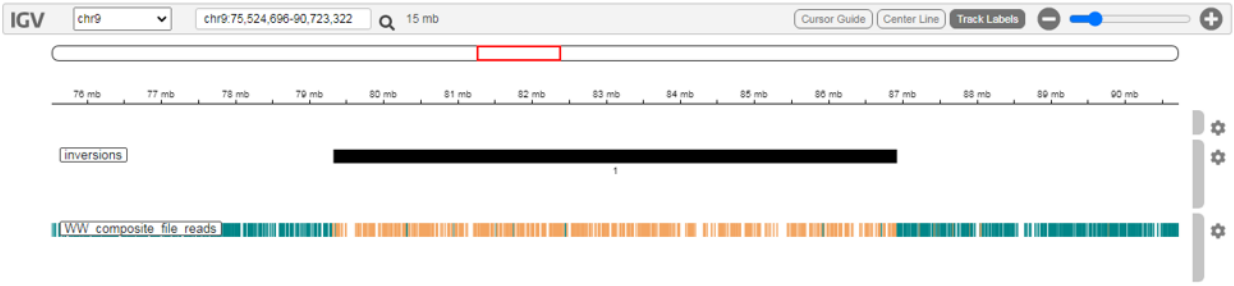


**Figure S4. Example of a misorient identified by InvertypeR (chr9: 76 – 91 Mb) in IGV.** Coloured bars indicate aligned Strand-seq reads, and the colour indicates the orientation (blue-green = forward, orange = reverse).

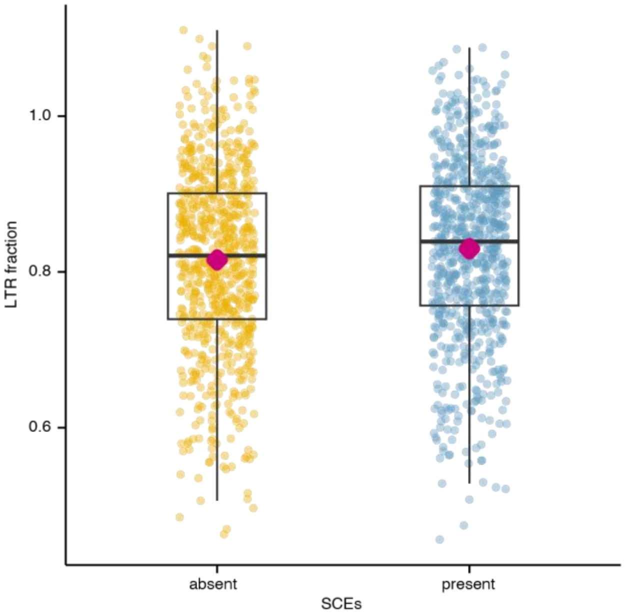


**Figure S5. Association between SCEs and combined LTR retrotransposons (Copia, Gypsy, other LTRs).** SCE occurrence and cumulative fraction of sequence corresponding to LTRs are compared in 2 Mbp windows. Box plots show the median, box edges represent the $25^{th}$ and $75^{th}$ percentiles, whiskers represent the maximum/minimum data points within 1.5x interquartile range outside box edges. Purple diamonds represent mean values. Values of the LTR fraction can reach values above 1 in some windows because the different LTR categories can be nested, resulting in double-counting of base pairs in the 2 Mbp window.

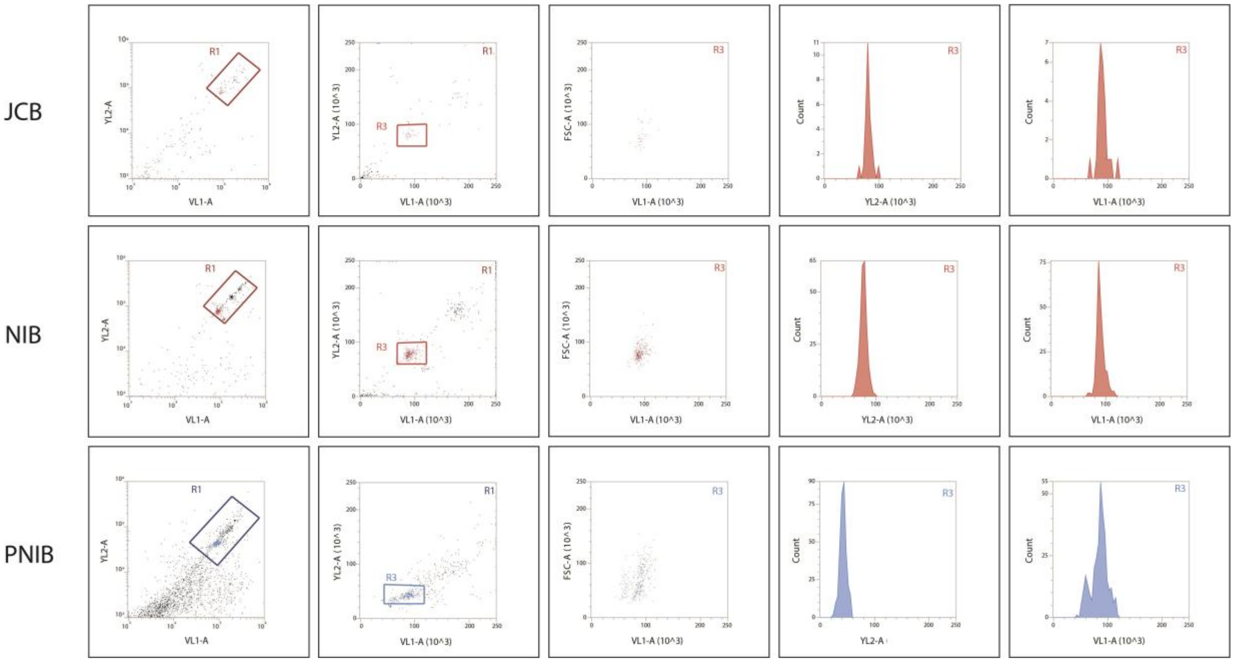


**Figure S6. Effects of nuclei isolation buffers on recovery of sunflower nuclei.** Nuclei were isolated from sunflower shoot apices using three different nuclei isolation buffers: JCB[2], a nuclei isolation buffer (NIB) developed for this study and based on JCB (with addition of 1% PVP-40 + 1% Triton X-100 + 0.1% phenylmethylsulfonyl fluoride), and a plant nuclei isolation buffer (PNIB) previously used for sunflower nuclei flow cytometry[3]. Approximately the same weight of shoot apices at similar development stages were prepared in the three buffers and analyzed by flow cytometry, with a fixed injection volume of 200 uL. Nuclei populations were gated (R1) on a Hoechst (VL1) x PI (YL2) log-scale plot; R1 nuclei population was visualized on an FSC x SSC plot to set a debris-exclusion gate (R2; not shown). Finally, a G1 nuclei gate (R3) was set on a R1-gated Hoechst (VL1) x PI (YL2) linear-scale plot. The G1 nuclei population was visualized on a Hoechst (VL1) x FSC plot to check for potential aggregates and sufficient resolution of the Hoechst signal for BrdU discrimination. JCB samples showed low background levels of debris with an estimated G1 nuclei enrichment of $0.6\% \pm 0.1\%$ (N=3). NIB samples showed a low background level of debris with moderate-to-tight nuclei G1 population with an estimated G1 nuclei enrichment of $5.0\% \pm 0.5\%$ (N=3). PNIB samples showed higher background debris and a more diffuse G1 nuclei population with an estimated G1 nuclei enrichment of $3.2\% \pm 1.6\%$ (N=3). NIB had an improved yield of clean nuclei compared to JCB or PNIB, and was therefore used for sunflower nuclei isolation in this study.

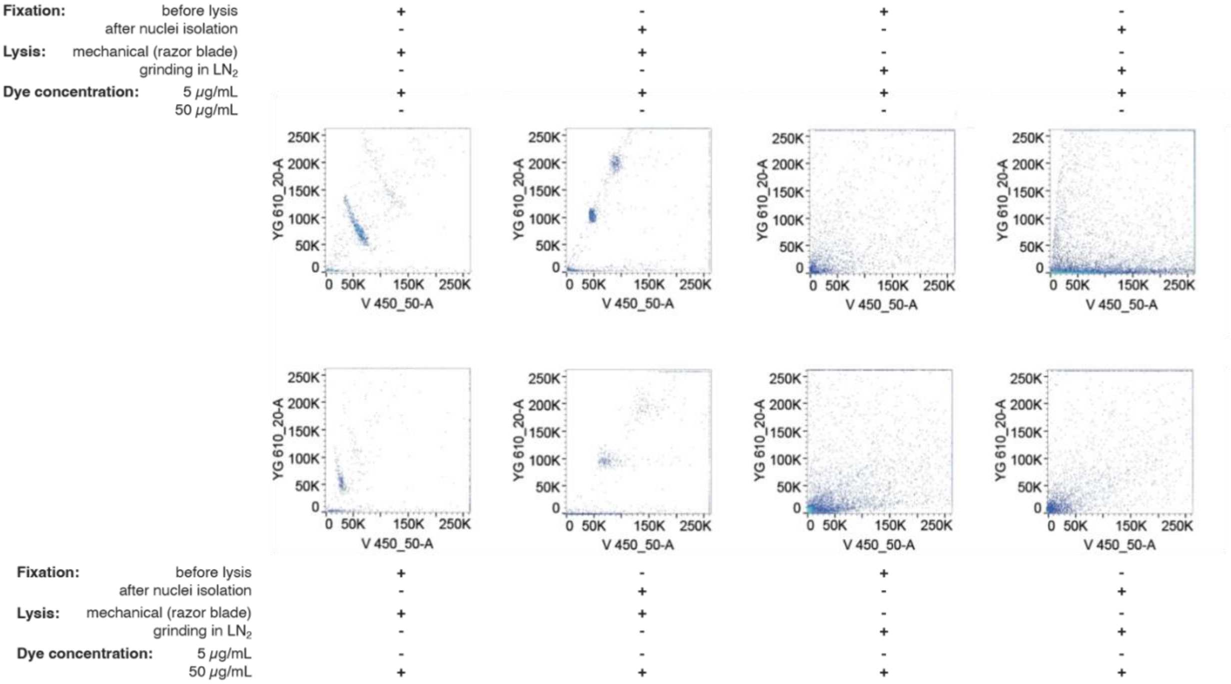


**Figure S7. Effects of preparation and staining on sunflower nuclei recovery and resolution for fluorescence-activated nuclei sorting.** Shoot apexes of sunflower Ha412HO seedlings were isolated using JCB + 1% PVP buffer. Different treatments were tested for fixation (performed before cell lysis or after nuclei isolation) and cell disruption methods (mechanical disruption with a razor blade, or grinding with mortar and pestle in the presence of liquid nitrogen), as well as different concentrations of nuclear dyes (5 or 50 µg/mL). Nuclei were sequentially stained with PI and Hoechst 33258 and visualized on a bivariate dot plot (YG610/20 x V450/50) to assess how the nuclei isolation method affects the nuclei population resolution for BrdU discrimination. Isolation quality was assessed based on level of debris and resolution of the G1/G2 nuclei populations (cluster tightness). Preparations with absence of clear populations (grinding) or smearing (pre-fixed samples) were judged of inadequate quality for nuclei isolation. Lower concentrations of nuclear dyes (5 µg/mL each) gave a suitable resolution and were selected to reduce background noise. Between 5~50k events were analyzed per sample on a BD LSRFortessa (BD Biosciences, San Jose, California).

### Supplementary tables

**Table S4.** Volumes of reagents dispensed per well for Strand-seq library preparations for sunflower nuclei.

| Volume | Reagent |
| --- | --- |
| - | Dry forward and reverse index primers[4] (originally 2.4 nL each at 10 μM) |
| 7.4 nL | CutSmart++ buffer* |
| 0.3 nL | Single nucleus |
| 0.3 nL | Qiagen protease (5 mg/mL) |
| 4 nL | Fragmentation/A-tailing mix: 0.4 nL each AluI/HpyCH4V, 3.2 nL polishing buffer** |
| 4 nL | Ligation mix: 0.27 nL adapter (24 μM), 0.27 nL Hoechst 33258 (60 μg/mL), 0.53 nL Codexis ligase, 2.93 nL ligation buffer*** |
| 1 nL | Qiagen protease (5 mg/mL) |
| 31 nL | PCR mix[4] |

* 50 mM potassium acetate, 20 mM Tris acetate pH 7.9, 10 mM magnesium acetate, 0.1% bovine serum albumin, 0.1% Triton X-100, 0.05% Tween-20

** 57.7 mM potassium acetate, 23.1 mM Tris acetate pH 7.9, 11.5 mM magnesium acetate, 0.058% Tween-20, 3.12 mM dATP

*** 68.2 mM potassium acetate, 27.3 mM Tris acetate pH 7.9, 13.6 mM magnesium acetate, 0.068% Tween-20, 54.5 mM DTT, 5.45 mM ATP
